# Not All Bilinguals Are Alike: Cerebellar Language Network Connectivity Varies Across Data-Driven Bilingual Phenotypes

**DOI:** 10.64898/2026.12.28.777126

**Authors:** FangDa Leng, Maria Luisa Mandelli, Mandy Wigdorowitz, Clara Li, Aparna Venugopal, Joanne Wu, Kevin Li, Julio C. Rojas, Nithin Thanissery, Sarath Govindaraj, Faheem Arshad, Yu Chen, Xinge Zhao, Maria Luisa Gorno-Tempini, Sid O’Bryant, Ganesh M. Babulal, Melissa Petersen, Suvarna Alladi, Boon Lead Tee

**Author notes:** Corresponding author: Boon Lead Tee, MD, MS, Edward and Pearl Fein Memory and Aging Center, University of California, San Francisco 675 Nelson Rising Lane, Suite 190, San Francisco, CA 94158, USA.

## Abstract

Bilingual experience is multidimensional, but its relationship with intrinsic brain organization in later life remains unclear. We characterized spoken and written proficiency, use, and dominance in 118 cognitively healthy older Chinese-English bilingual or multilingual adults. Graph-based community detection identified three bilingualism-biliteracy phenotypes: Literacy-Imbalanced, Balanced Biliterate, and Written-Leaning Bilinguals. Resting-state functional MRI and independent component analysis revealed phenotype differences in language-network connectivity with right posterior cerebellar lobule VI and Crus I, with greater connectivity in Literacy-Imbalanced Bilinguals. Higher written L2 proficiency and dominance were associated with lower cerebellar and frontal connectivity; greater written L2 use was associated with lower connectivity in cerebellar and additional cortical regions. No significant associations emerged for spoken L2 or L1 measures. These findings highlight written L2 experience as a dimension of bilingual heterogeneity associated with intrinsic language-network organization in later adulthood.

## Introduction

More than half of the world’s population speaks more than one language, making bilingualism a common human experience rather than an exception (Abutalebi & Weekes, 2014; Bialystok, 2017). Behavioural neurology and neuroscience are increasingly called upon to understand the complexities of the bilingual brain and translate this knowledge into more accurate diagnoses and equitable care for bilingual or multilingual populations (Abutalebi & Weekes, 2014; Rivera Mindt et al., 2008). Nevertheless, the field lacks a unified theoretical framework or consensus on fundamental definitions, with conceptualizations of bilingualism ranging from Bloomfield’s criterion of “native-like control of two languages” to broader contemporary accounts emphasizing the presence and use of two or more languages in an individual’s life (Schwarzer et al., 2021). Individuals described as bilingual may differ substantially in when and how they acquired each language, their spoken and written proficiency, the frequency and contexts of language use, and the balance between their languages (DeLuca et al., 2019). Although traditionally characterized in categorical or unidimensional terms, bilingualism is increasingly conceptualized as a multidimensional, dynamic experience (Luk & Bialystok, 2013). These dimensions may have distinct associations with cognitive function and brain organization, while also varying systematically across sociolinguistic environments (DeLuca et al., 2020; Lu & Yang, 2025; Wigdorowitz, 2025; Wigdorowitz et al., 2022). Moreover, patterns of language acquisition, proficiency, and use may co-occur differently across sociolinguistic settings, giving rise to distinct configurations of bilingual experience within each population (Gullifer et al., 2021; Raisman-Carlovich et al., 2025). Consequently, “bilingualism” in one population may not be directly comparable to “bilingualism” in another unless it is operationalized consistently across multiple dimensions to capture population-specific patterns of language acquisition, proficiency, and usage. Inadequate characterization of this heterogeneity may contribute to inconsistent findings regarding the cognitive effects of bilingualism and limit their interpretation and generalizability. This need is especially pressing in later life, when accumulated language experience intersects with age-related changes in cognition and brain organization, yet older adults remain underrepresented in bilingual neuroscience.

Data-driven approaches offer a principled means of addressing this complexity by identifying recurring configurations across multiple dimensions of bilingual experience without imposing predefined categories (Beatty-Martínez & Titone, 2021; Navarro-Torres et al., 2021). By revealing how dimensions of bilingual experience naturally co-occur within a population, these approaches can capture heterogeneity obscured by examining each dimension in isolation, while highlighting aspects of bilingualism that a given population is particularly well positioned to illuminate. An emerging literature has demonstrated the value of this person-centered framework and highlighted that the resulting bilingual profiles may vary across populations and stages of life, reflecting sociolinguistic context and dynamic patterns of language experience rather than universal or fixed categories (Chung-Fat-Yim et al., 2025; Francot et al., 2021). Nevertheless, person-centered approaches remain uncommon in bilingual neuroimaging research, particularly among older Chinese American adults.

An especially underexamined dimension of bilingual experience is biliteracy. Spoken bilingualism does not necessarily entail proficiency in reading and writing both languages, and the neural signatures of bilingual language experience may depend partly on the writing systems an individual has acquired. Prior literature has shown that literacy reorganizes functional interactions across visual and language networks, while the neural architecture of L2 reading is shaped by native-language literacy experience and by the extent to which a second writing system is assimilated into or accommodated by existing reading circuitry (López-Barroso et al., 2020; Nelson et al., 2009; Tan et al., 2003). This may be particularly consequential for Chinese-English bilinguals because Chinese uses a logographic writing system with morphosyllabic mappings, whereas English uses an alphabetic system with grapheme-phoneme mappings, placing different demands on visual-orthographic and orthography-to-phonology mapping (Nelson et al., 2009; Perfetti, 2007). Biliteracy therefore constitutes a distinct dimension of language experience that may contribute to individual differences in neural organization beyond those associated with spoken bilingualism alone.

Much of the bilingual neuroimaging literature has focused on children and younger adults, during periods of active language acquisition and heightened neural plasticity. Later adulthood offers a complementary window into whether differences associated with accumulated bilingual and biliterate experience relate to brain organization in the context of aging. Neuroimaging studies have associated bilingual experience with variation across distributed neural systems, including frontotemporal language regions, frontal-subcortical and parietal networks supporting speech and language control, occipitotemporal pathways involved in reading, and cerebellar regions (Liu et al., 2025). Although a broadly shared cortical language network has been identified across languages (Malik-Moraleda et al., 2022), bilingual experience may be associated with differences in its connectivity with regions supporting language control, orthographic processing, and performance monitoring (Berken et al., 2016; Geng et al., 2023; Gullifer et al., 2018; Zhang et al., 2014). These connectivity patterns may vary with age of acquisition, proficiency, language use, and literacy, underscoring the value of examining these experiences jointly through multidimensional profiles of spoken and written language experience (Gullifer et al., 2018; Perfetti, 2007; Pliatsikas et al., 2020; Sun et al., 2019; Zhang et al., 2014).

Resting-state functional magnetic resonance imaging (fMRI) provides a task-independent means of examining functional coupling within and/or beyond language-related networks, reducing potential variability introduced by language-specific task demands and performance measures (Battistella et al., 2020; Ren et al., 2022; Tie et al., 2014). By integrating population-derived profiles of spoken and written language experience with whole-brain analyses of language-network connectivity, the present study examines how bilingualism and biliteracy relate to neural organization in older Chinese American adults.

Here, we investigated multidimensional bilingual phenotypes in older Chinese American adults who were Chinese–English bilinguals, a pairing that spans distinct language families and writing systems. Applying graph-based community detection to spoken and written measures of proficiency, use, and dominance, without prespecifying the number or characteristics of groups, we identified distinct bilingual phenotypes with partially overlapping language-experience profiles. Using resting-state fMRI, we show that these phenotypes differ in intrinsic language-network connectivity, most prominently in right cerebellar Crus I/II and lobule VI. Greater written L2 proficiency, use, and dominance were further associated with reduced language-network connectivity in cerebellar and left superior frontal regions, indicating that written language experience is an additional dimension of bilingual variation reflected in intrinsic network organization.

## Methods

### Study participants

Participants were recruited at the University of California, San Francisco Fein Memory and Aging Center from May 2024 to March 2026. Cognitive status was established by multidisciplinary consensus integrating findings from neurological examination, comprehensive neuropsychological assessment, and the Clinical Dementia Rating (CDR). The neuropsychological assessment included Cognitive Abilities Screening Instrument (CASI) (Teng et al., 1994), the Mini-Mental State Examination (MMSE) (Folstein et al., 1975), and additional measures of naming, verbal fluency, memory, attention, executive function, reading, and visuospatial performance (Table S1). Eligibility was limited to cognitively unimpaired bilingual or multilingual participants who underwent 3 Tesla brain MRI scans and whose L1 and L2 comprised of English and a Chinese language, in either order. Chinese language varieties represented in the cohort included Mandarin, Yue family (Cantonese and Toishanese), Min family (Hokkien, Taiwanese, Swatownese, Hainanese), and Hakka. Exclusion criteria included hearing or visual impairments that would interfere with study procedures, a history of neurological disorders, and a consensus diagnosis of cognitive impairment according to a comprehensive neuropsychological assessment. This resulted in a study cohort of 118 cognitively healthy adults, with a mean age of 66 years (*SD* = 9), a mean of 16.6 years of education (*SD* = 3.5); 97 participants (82%) were women.

The UCSF Institutional Review Board approved all procedures, and all participants provided written informed consent. The authors assert that all procedures contributing to this work comply with the ethical standards of the relevant national and institutional committees on human experimentation and with the Helsinki Declaration of 1975, as revised in 2008.

### Language experience features

Language experience was characterized in LINGHUA study using a multidimensional language experience survey. The language survey was informed by selected domains of the Language History Questionnaire (LHQ) 3.0 (Li et al., 2020) and expanded to assess additional dimensions of multilingual experience, including language switching, linguistic distance, sociolinguistic context (Wigdorowitz et al., 2023). The scoring framework of the current study derived separate spoken and written indices of proficiency and current language use for each reported language.

### Language proficiency

Participants rated their proficiency in listening, speaking, reading, and writing in each of their languages on 7-point Likert scales. Responses were transformed to a common 0-1 scale, with higher values indicating greater self-perceived proficiency. Spoken and written proficiency indices were calculated as the equally weighted averages of listening and speaking scores, and reading and writing scores, respectively (equations 1 and 2).

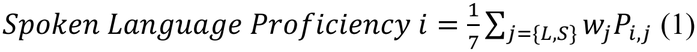

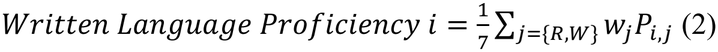

In these equations, (L), (S), (R), and (W) denote listening, speaking, reading, and writing, respectively. P *_i,j_* stands for a participant’s self-rated proficiency level to the *j*th component of i^th^ language. W_j_ represents a weight assigned to the *j*th linguistic component and each of the two components within a modality was assigned an equal weight of 0.5.

### Language usage

A current usage profile of each language was also quantified separately for spoken and written modalities. Participants estimated the number of hours per day they spent listening to, speaking, reading, and writing in each language. Component-level estimates were normalized relative to 16 waking hours per day and averaged with equal weighting within each modality. Spoken use was derived from listening and speaking, whereas written use was derived from reading and writing (equations 3 and 4). Higher scores indicated more frequent use of the corresponding language within that modality.

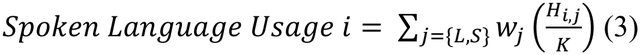

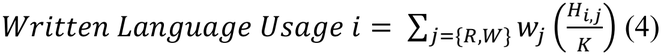

Here, H*_i,j_* stands for the total estimated number of hours per day a participant spent on the j^th^ linguistic aspect (e.g., speaking) of i^th^ language. The normalization constant (K) was set to 16, corresponding to an assumed 16 waking hours per day.

### Language dominance

Language dominance was defined separately for spoken and written modalities by combining proficiency and daily usage with equal contribution. Specifically, the normalized proficiency term and normalized usage term were each weighted by 1/2 and then summed across components within a modality (equations 5 and 6). This yielded spoken and written dominance scores ranging from 0 to 1, where higher values indicated greater functional dominance in that language.

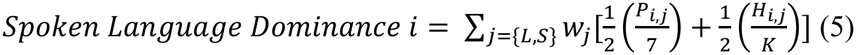

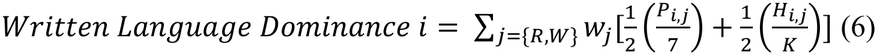

L1 was defined as the participant’s most dominant language based on the highest dominance score (averaged across written and spoken dimension), and L2 as the second most dominant language. These labels denote dominance rather than first and second acquisition order. Language dominance scores were also included in subsequent phenotyping analysis for theoretical completeness, as relative L1-L2 balance is an explicitly theorized dimension of bilingual experience (DeLuca et al., 2019).

### Data-driven phenotype derivation using community detection

We applied graph-based community detection to survey-derived indices of language proficiency, use, and dominance to identify groups of participants with similar multidimensional language profiles (Blondel et al., 2008). This approach represents participants as nodes in a similarity network and identifies densely interconnected communities by optimizing network modularity. It is well suited to multidimensional bilingual experience because it does not require the number of communities to be prespecified nor does it impose assumptions of spherical clusters or a particular distribution of the underlying features, allowing naturally occurring patterns of similarity among participants’ language-experience profiles to inform community identification.

Twelve language experience features were included: six features for each of the two most dominant languages, comprising proficiency, use, and dominance in both spoken and written modalities. These features were used to compute pairwise Euclidean distances between participants. Distances were converted into similarities using an exponential kernel (*S_i_*_j_ = *e*^−*d*^*^i^*^j^). Self-connections were removed and the similarity matrix was converted into a binary adjacency matrix by retaining the 25% of connections with the highest similarity values and setting all remaining connections to zero.

The connection density threshold was selected through a data-driven procedure in which community structure was evaluated across thresholds from 15% to 40%. Thresholds below 25% produced network fragmentation, yielding 6 to 10 communities that reflected disconnected subgraphs rather than meaningful phenotype clusters. At 25%, the first stable three-community partition emerged. Thresholds from 30% to 40% recovered the same three-community structure with good agreement relative to the 25% solution (ARI = 0.77–0.92), confirming stability of the phenotype structure above this critical density. The 25% threshold was therefore retained as the minimum sufficient density that avoids fragmentation while yielding a parsimonious and fully connected community partition (see Table S2).

Louvain community detection was applied to the resulting network to obtain a partition through modularity optimization, yielding three distinct participant communities. Notably, Louvain community detection assigns each participant to a single community. The number of clusters was evaluated using a complementary hierarchical clustering analysis of the same Euclidean distance matrix, with average silhouette width assessed for solutions containing 2 to 10 clusters. The hierarchical clustering approach also endorsed a 3-cluster solution (see Figure S1).

Cluster robustness was evaluated using 1,000 bootstrap iterations. In each iteration, participants were resampled with replacement, the similarity network was reconstructed using the same procedure, and the top 25% strongest edges were retained before repeating Louvain clustering. Agreement between the original and bootstrap-derived partitions was quantified using the ARI. In addition, a co-assignment probability matrix was generated to estimate how consistently pairs of participants were assigned to the same community across bootstrap samples.

As language dominance was mathematically derived from proficiency and use, its inclusion may introduce potential redundancy into the community-detection analysis. We therefore conducted a sensitivity analysis excluding the dominance variables and compared the resulting partition with the original three-community solution derived from all prespecified language-experience features.

### Brain MRI data and analysis

#### MRI acquisition

Participants underwent brain MRI scanning on a Siemens Prisma 3T system equipped with a 64-channel head coil. During resting-state fMRI acquisition, participants were instructed to remain still and awake with their eyes open. A high-resolution T1-weighted image was acquired using a magnetization-prepared rapid gradient echo (MPRAGE) sequence with the following parameters: repetition time (TR) = 2300ms, echo time (TE) = 2.98ms, inversion time (TI) = 900ms, flip angle = 9°, matrix size = 256×256, voxel size = 1× 1 × 1 mm³, and 176 sagittal slices. Resting-state functional MRI was acquired using a multiband echo-planar imaging (EPI) sequence sensitive to blood-oxygen-level-dependent (BOLD) contrast with the following parameters: TR = 850ms, TE = 32.80ms, multiband acceleration factor = 6, flip angle = 45°, matrix size = 96 × 96, voxel size = 2.2 × 2.2 × 2.2 mm³, 66 slices, anterior-to-posterior phase-encoding, and 560 volumes (approximately 8 min). For susceptibility-distortion correction, two additional spin-echo EPI volumes were acquired with opposite anterior-to-posterior and posterior-to-anterior phase-encoding directions.

#### Image preprocessing

Image preprocessing was performed using fMRIPrep 25.1.4 (Esteban et al., 2019), based on Nipype 1.10.0 (Gorgolewski et al., 2011). Structural T1-weighted images underwent bias-field correction, skull stripping, and tissue segmentation into grey matter, white matter, and cerebrospinal fluid. Images were then nonlinearly normalized to standard MNI152NLin2009cAsym space using ANTs registration. For fMRI, susceptibility distortion correction was performed using spin-echo EPI images acquired with opposite phase-encoding directions (AP/PA) and TOPUP (Andersson et al., 2003). Functional images were corrected for head motion using MCFLIRT, then co-registered to the individual T1-weighted image using boundary-based registration and resampled to standard space.

Subsequent functional connectivity analyses were performed using CONN toolbox (Whitfield-Gabrieli & Nieto-Castanon, 2012), implemented in SPM12 (https://www.fil.ion.ucl.ac.uk/spm/). Preprocessed functional images were spatially smoothed with a 6-mm full-width at half-maximum Gaussian kernel. Denoising was performed by regression of five anatomical CompCor components each from white matter and cerebrospinal fluid, 12 motion parameters (rigid-body estimates and first derivatives), outlier volumes identified by artifact detection, session effects, and linear trends. Residual BOLD time series were then band-pass filtered (0.008–0.09 Hz). Participant-level head-motion and scan-quality summaries comprised mean framewise displacement (FD; mm), maximum FD (mm), and valid scan ratio (Table S3).

#### Imaging analysis

Group independent component analysis (ICA) was used to identify large-scale intrinsic connectivity networks. Functional data first underwent subject-level dimensionality reduction using singular value decomposition, followed by group-level dimensionality reduction and FastICA decomposition into 40 independent components. Subject-specific spatial maps and associated time series were subsequently reconstructed using GICA3 subject-level back-projection in CONN. This procedure yielded an individual spatial map for each component and participant, in which voxelwise values (beta weights) reflected the extent to which each voxel’s BOLD time series co-varied with the corresponding spatial component time series. These subject-specific beta-weight maps served as the connectivity measure in all second-level analyses.

To identify the language-related component, we evaluated the 40 spatial maps derived from this cohort against the language-network template provided in the CONN toolbox, quantified spatial overlap using the Dice coefficient, and assessed left-hemispheric lateralization and anatomical correspondence with language-related regions. The selected component demonstrated highest measurable overlap with the language network template (Dice coefficient = 0.27), clear left hemispheric lateralization, and prominent loadings on left inferior and middle frontal cortex, posterior middle temporal cortex, and angular/inferior parietal regions, together with right posterior cerebellar regions (Crus I/II) (Figure S2, Table S4).

### Statistical analyses

All statistical analyses were performed using R version 4.4.2. First, demographic and clinical characteristics of the full cohort and each community-derived bilingualism-biliteracy profile were summarized using means and standard deviations for continuous variables, except ages of acquisition, which were summarized as medians and interquartile ranges, and frequencies and percentages for categorical variables. Cognitive scores were summarized as medians [Q1, Q3] (Table S1), and head-motion/scan-quality measures as means (SD) (Table S3). Comparisons across the three phenotypes used Kruskal-Wallis tests or analysis of variance as appropriate for continuous variables and Pearson’s chi-square tests for categorical variables. Post-hoc t-tests were performed for continuous variables showing significant cross-group differences. For cognitive measures, p-values were adjusted using the Benjamini–Hochberg false discovery rate (FDR) procedure; both uncorrected p-values and FDR q-values are reported, with q < .05 indicating significance after correction.

Voxelwise second-level analyses on imaging data were performed using participant-specific spatial loading maps of the identified language network component. We first used an analysis of covariance to test for overall differences in language network connectivity across the bilingualism-biliteracy phenotypes. This was followed by post-hoc pairwise comparisons between phenotypes. To examine associations between individual differences in L2 experience and language-network connectivity, voxelwise regression analyses used spoken and written L2 proficiency, use, and dominance as continuous predictors and participant-specific spatial loadings as the outcome. Age, sex, and years of education were included as covariates in all the imaging analyses. Age of acquisition was examined descriptively to contextualize the language-experience profiles but was not included as a covariate, as imaging analyses aim to characterize associations with current proficiency, use, and dominance without isolating these associations from acquisition history. Statistical inference used cluster-level correction based on Gaussian random field theory, with an initial voxel-wise threshold of *p* < .001 and cluster-level family wise error (FWE) correction at *p* < .05.

## Results

### Data-driven bilingual-biliteracy phenotypes

A total of 118 cognitively healthy Chinese American bilingual participants were included in the analyses. Graph-based community detection identified a three-community structure with moderate modular organization (modularity = 0.32, Figure 1). Across 1,000 bootstrap iterations, community assignments demonstrated moderate to good stability (mean adjusted Rand index = 0.64, *SD* = 0.14), supporting within-sample stability of the overall three-profile structure. Excluding the derived dominance measures yielded a highly similar partition (adjusted Rand index = 0.92), indicating that the three-profile structure was not dependent on these measures.

**Figure 1.**
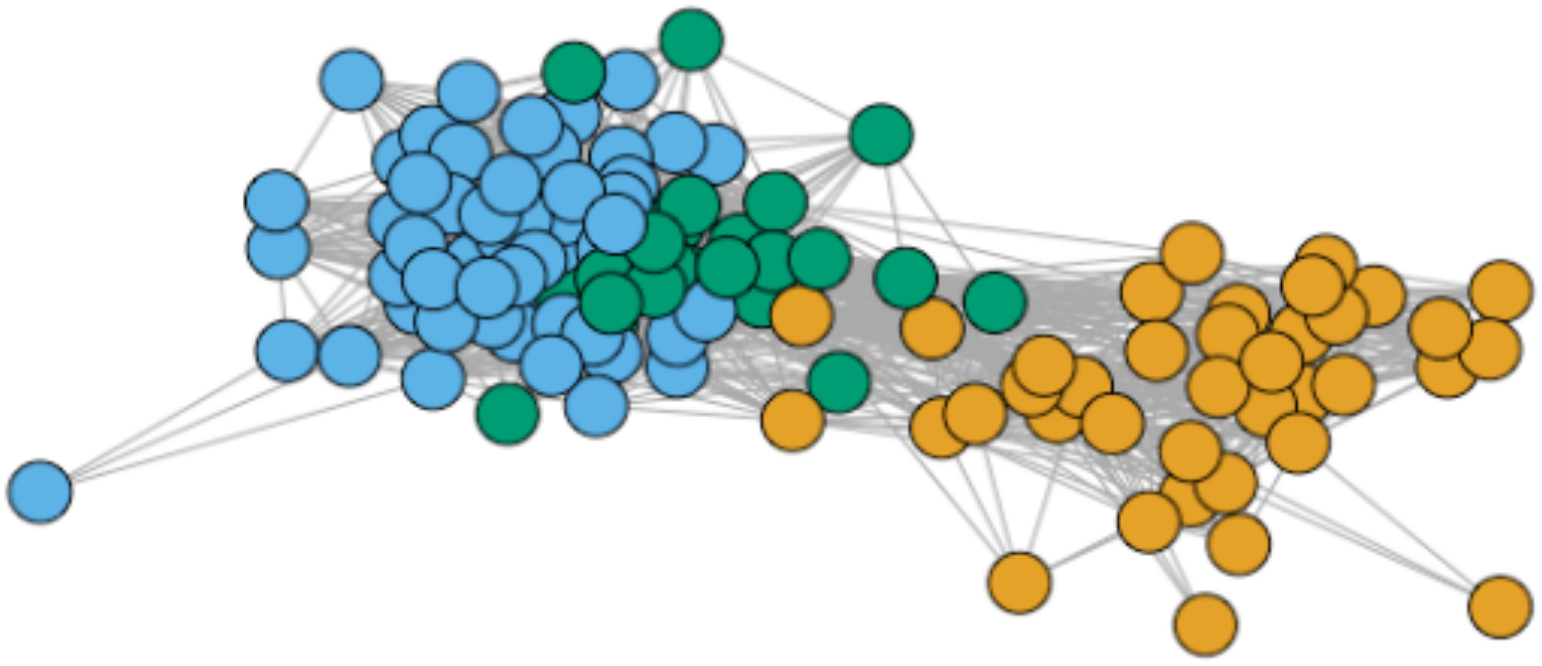
Data-driven bilingualism–biliteracy phenotypes identified by community detection. Graph-based community detection was applied to multidimensional measures of spoken and written L1 and L2 proficiency, language use, and dominance. Participants are represented as nodes, with edges reflecting pairwise similarity in language-experience profiles after retaining the strongest 25% of connections. Louvain community detection identified three phenotypes: Literacy-Imbalanced Bilinguals (*n* = 42; yellow), Balanced Biliterate Bilinguals (*n* = 57; blue), and Written-Leaning Bilinguals (*n* = 19; green).

Three bilingualism-biliteracy phenotypes emerged: Cluster 1 (*n* = 42), Cluster 2 (*n* = 57), and Cluster 3 (*n* = 19). The groups did not differ significantly in age, sex distribution, years of education, or most L1 language measures (Table 1). However, between-group differences were observed in L1 written use (p = .01), L1 age of acquisition (p = .011) and L2 age of acquisition (p < .001). Median ages of L1 acquisition were 3.5, 1, and 0 years in Clusters 1, 2, and 3, respectively; the corresponding medians for L2 were 4, 12, and 7 years, with a significant pairwise difference between Clusters 1 and 2 (Table 1). The phenotypes also differed significantly in L2 proficiency, use, and dominance across both spoken and written modalities (all p ≤ .001).

**Table 1.** Demographic and language experience characteristics across bilingual-biliteracy phenotypes.

| **Cluster** | **Cluster 1:**<br>**Literacy-Imbalanced Bilingual**<br>(*n* = 42) | **Cluster 2:**<br>**Balanced Biliterate Bilingual**<br>(*n* = 57) | **Cluster 3:**<br>**Written-Leaning Bilingual**<br>(*n* = 19) | ***p*-value** |
|---|---|---|---|---|
| **Demographic** |  |  |  |  |
| **Age (years)** | 65 (8) | 67 (9) | 66 (9) | 0.6 |
| **Male (*n*,%)** | 5 (12) | 13 (23) | 3 (16) | 0.4 |
| **Female (*n*,%)** | 37 (88) | 44 (77) | 16 (84) |  |
| **Education (years)** | 16.5 (2.5) | 16.4 (4.2) | 17.8 (3.0) | 0.3 |
| **Language Experiential features (L1 and L2)** |  |  |  |  |
| **L1 age of acquisition\*** | 3.5 (4.0) | 1.0 (6.0) | 0 (2.0)<sup>b</sup> | 0.01 |
| **L2 age of acquisition\*** | 4 (4)<sup>a</sup> | 12 (8)<sup>a</sup> | 7 (12) | <0.001 |
| **L1 spoken proficiency** | 0.94 (0.13) | 0.95 (0.09) | 0.97 (0.07) | 0.5 |
| **L1 written proficiency** | 0.92 (0.15) | 0.89 (0.13) | 0.91 (0.16) | 0.5 |
| **L1 spoken usage** | 0.57 (0.22) | 0.60 (0.26) | 0.53 (0.19) | 0.5 |
| **L1 written usage** | 0.19 (0.08) | 0.15 (0.12)<sup>c</sup> | 0.24 (0.14)<sup>c</sup> | 0.01 |
| **L1 spoken dominance** | 0.75 (0.14) | 0.77 (0.16) | 0.74 (0.11) | 0.7 |
| **L1 written dominance** | 0.56 (0.10) | 0.52 (0.10) | 0.58 (0.09) | 0.052 |
| **L2 spoken proficiency** | 0.56 (0.25)<sup>a,b</sup> | 0.80 (0.13)<sup>a,c</sup> | 0.68 (0.09)<sup>b,c</sup> | <0.001 |
| **L2 written proficiency** | 0.17 (0.16)<sup>a,b</sup> | 0.75 (0.14)<sup>a,c</sup> | 0.62 (0.11)<sup>b,c</sup> | <0.001 |
| **L2 spoken usage** | 0.31 (0.16)<sup>a</sup> | 0.44 (0.15)<sup>a,c</sup> | 0.24 (0.10)<sup>c</sup> | <0.001 |
| **L2 written usage** | 0.03 (0.03)<sup>a,b</sup> | 0.13 (0.11)<sup>a</sup> | 0.10 (0.09)<sup>b</sup> | <0.001 |
| **L2 spoken dominance** | 0.43 (0.18)<sup>a</sup> | 0.61 (0.10)<sup>a,c</sup> | 0.45 (0.09)<sup>c</sup> | <0.001 |
| **L2 written dominance** | 0.10 (0.08)<sup>a,b</sup> | 0.45 (0.08)<sup>a,c</sup> | 0.37 (0.07)<sup>b,c</sup> | <0.001 |

Continuous variables are presented as mean (standard deviation), except \*age of acquisition, which is reported in years as median (interquartile range). Language usage, proficiency, and dominance are derived metrics from a self-reported questionnaire and ranges from 0 to 1 (inclusive). p-values are uncorrected for multiple comparisons.
<sup>a</sup>Significant difference between cluster 1 and 2; <sup>b</sup>Significant difference between cluster 1 and 3; <sup>c</sup>Significant difference between cluster 2 and 3.

Cluster 1 was characterized by moderate spoken L2 proficiency (*M* = 0.56, *SD* = 0.25) but markedly lower written L2 proficiency (*M* = 0.17, *SD* = 0.16), written language usage (*M* = 0.03, *SD* = 0.03), and written dominance (*M* = 0.10, *SD* = 0.08) than the other phenotypes. Given that this pronounced discrepancy was characterized primarily by limited written rather than spoken L2 experience, this group was designated as the **Literacy-Imbalanced Bilingual** phenotype. Cluster 2 demonstrated the strongest L2 proficiency profile with high and comparable spoken (*M* = 0.80, *SD* = 0.13) and written (*M* = 0.75, *SD* = 0.14) proficiency, accompanied by greater L2 usage and dominance across modalities, and was therefore classified as the **Balanced Biliterate Bilingual** phenotype. Cluster 3 showed intermediate and closely matched spoken (*M* = 0.68, *SD* = 0.09) and written (*M* = 0.62, *SD* = 0.11) L2 proficiency. Relative to Cluster 1, it showed intermediate spoken L2 proficiency and substantially greater written L2 proficiency, use (*M* = 0.10, *SD* = 0.09), and dominance (*M* = 0.37, *SD* = 0.07). This group was designated as the **Written-Leaning Bilingual** phenotype, reflecting greater written L2 experience than the Literacy-Imbalanced group alongside the lowest spoken L2 use in the cohort, while remaining below the Balanced Biliterate group on written L2 measures. Overall, the clustering solution suggests that heterogeneity within this bilingual cohort was driven less by variation in L1 maintenance and more by differences in L2 proficiency, daily use, and spoken-written balance.

Cognitive assessment scores showed no significant differences across the three phenotypes after FDR correction (all q ≥ .338; Table S1). CASI and MMSE total scores did not differ significantly (p = .723 and .708, respectively; both q = .901). The nominal group difference in CVLT delayed recall (p = .013) did not survive FDR correction (q = .338). Head-motion and scan-quality measures were comparable across phenotypes, with no significant differences in mean FD, maximum FD, or valid scan ratio (p = .443, .504, and .756, respectively; Table S3).

### Cerebellar-language network connectivity

An analysis of covariance adjusting for age, sex, and education revealed a significant phenotype effect on language-network connectivity in the right posterior cerebellum, with peaks in lobule VI and Crus I (p-FWE < .001; Figure 2A, Table S5). Post-hoc analyses demonstrated greater functional connectivity of right cerebellar lobule VI and Crus I with the language network in Literacy-Imbalanced Bilinguals than in Balanced Biliterate Bilinguals (p-FWE < .001; Figure 2B, Table S5). Literacy-Imbalanced Bilinguals also showed greater language network connectivity than Written-Leaning Bilinguals in an overlapping right cerebellar cluster with peaks in lobule VI and Crus I (p-FWE = .001; Figure 2C, Table S5). No significant differences were observed between Balanced Biliterate Bilinguals and Written-Leaning Bilinguals. Together, these findings indicate that bilingual phenotypes differing in language experience exhibit differences in functional connectivity of the language network with right posterior cerebellar regions.

**Figure 2.**
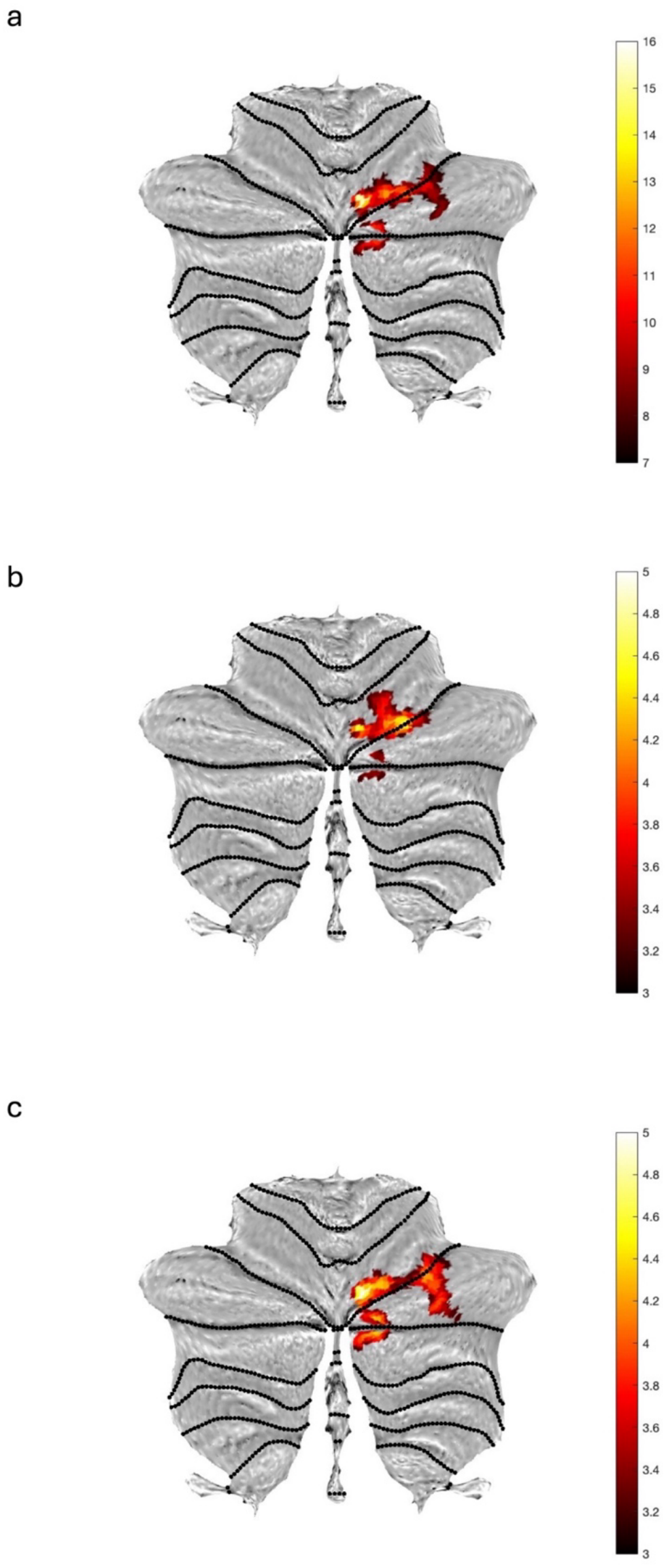
Differences in intrinsic language-network connectivity across bilingualism–biliteracy phenotypes. (a) Analysis of covariance identified a significant difference in language-network connectivity across the three phenotypes in a right posterior cerebellar cluster with peaks in lobule VI and Crus I. (b) Literacy-Imbalanced Bilinguals showed greater right cerebellar coupling with the language network than Balanced Biliterate Bilinguals. (c) Literacy-Imbalanced Bilinguals also showed greater right cerebellar connectivity than Written-Leaning Bilinguals. No significant differences were observed between Balanced Biliterate and Written-Leaning Bilinguals. Statistical inference was based on cluster-level family-wise error correction. Analysis was adjusted for age, sex, and education.

### Written L2 experience is associated with language-network connectivity

Voxelwise regression analyses examined associations between continuous L2 experience measures and language-network connectivity, adjusting for age, sex, and education. Higher written L2 proficiency was associated with lower connectivity in a right posterior cerebellar cluster with peaks in lobule VI, Crus I, and the vermis (p-FWE = .007), and in a left frontal cluster with middle and superior frontal peaks (p-FWE = .013; Figure 3A, Table S6). Higher written L2 dominance showed a similar negative association in right posterior cerebellar and left frontal clusters (p-FWE = .006 and .013, respectively; Figure 3B, Table S6).

**Figure 3.**
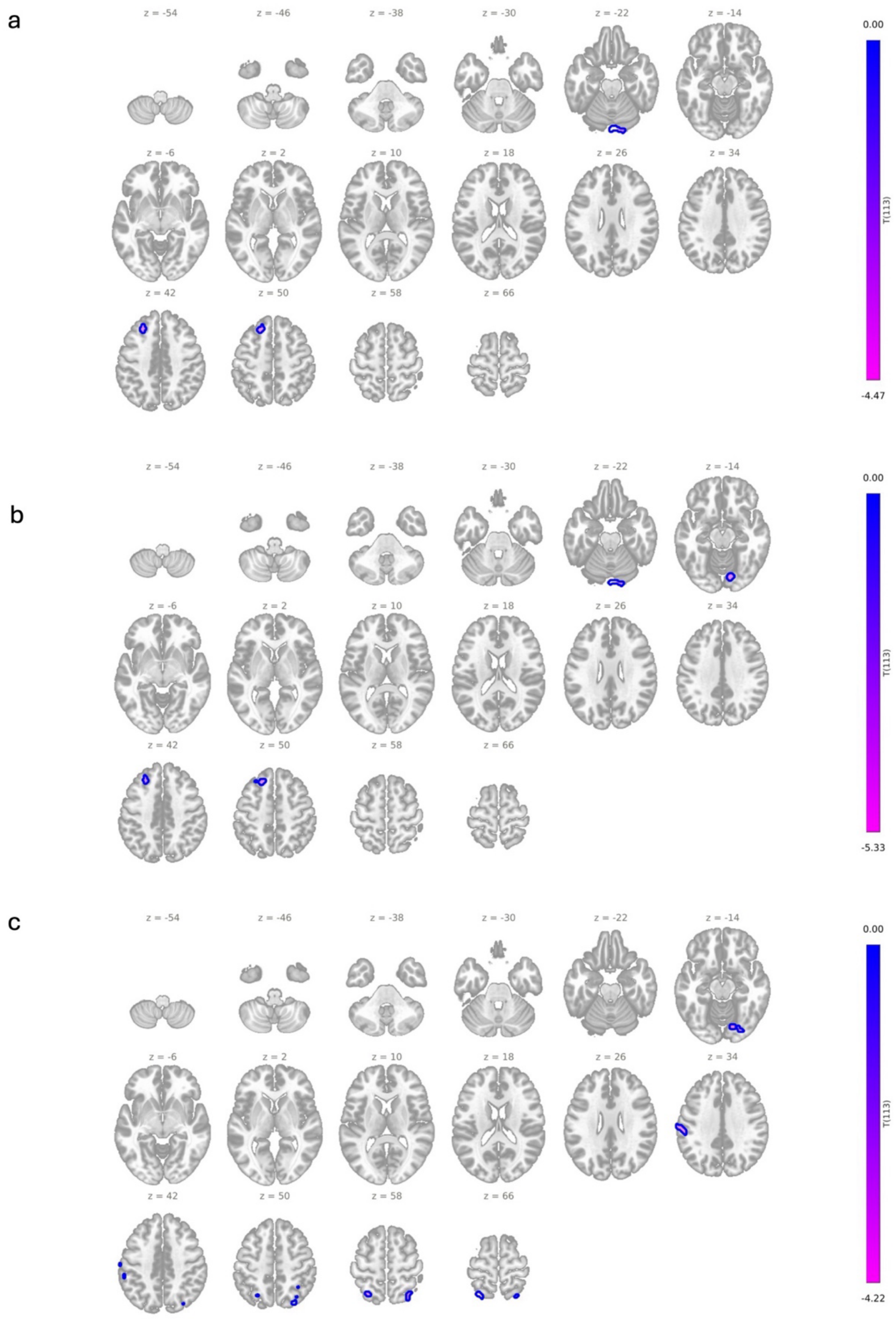
Associations between written L2 experience and intrinsic language-network connectivity. (a) Greater written L2 proficiency was associated with lower language-network connectivity in right posterior cerebellar and left frontal regions. (b) Greater written L2 dominance was similarly associated with lower connectivity in right posterior cerebellar and left frontal regions. (c) Greater written L2 use was associated with lower connectivity in left postcentral/supramarginal cortex, bilateral parietal regions, right lateral occipital cortex, and a cluster with peaks in right cerebellar Crus I and right occipital fusiform cortex. All analyses were adjusted for age, sex, and education. No significant associations were observed for the corresponding spoken L2 measures.

Greater written L2 use was associated with lower language-network connectivity in left postcentral/supramarginal cortex (p-FWE = .002), right superior parietal/lateral occipital cortex (p-FWE = .001), a cluster with peaks in right cerebellar Crus I and right occipital fusiform cortex (p-FWE = .021), and left superior parietal/precuneus cortex (p-FWE = .027; Figure 3C, Table S6). No significant associations were observed for spoken L2 proficiency, use, or dominance, or for any L1-related measures.

## Discussion

This study aimed to identify bilingualism-biliteracy phenotypes from similarities in language experience among older Chinese American adults who were Chinese-English bi- or multilinguals, using multidimensional measures of spoken and written language experience, and to determine whether these phenotypes were associated with intrinsic language-network connectivity. We identified three population-derived bilingualism-biliteracy phenotypes, differentiated primarily by variation in L2 proficiency, use, and spoken-written balance, with limited distinction across L1 experiential measures. These phenotypes differed in the functional connectivity of the language network with the right posterior cerebellum. Complementary analyses showed that written L2 proficiency and dominance were associated with connectivity in cerebellar and frontal regions, while written L2 use was associated with connectivity in cerebellar, occipital, and parietal regions. No significant associations were observed for the corresponding spoken L2 measures. These findings characterize bilingualism-biliteracy as a multidimensional construct and identify associations between written L2 experience and intrinsic brain organization in later adulthood.

The present findings align with a broader shift in bilingualism research from binary classifications toward multidimensional characterizations of language experience. Contemporary frameworks increasingly recognize that bilingualism varies along multiple interrelated dimensions, including age of acquisition, proficiency, language usage, dominance, switching frequency, and interactional context, and that these dimensions may differentially shape cognitive and neural outcomes (Dash et al., 2022; DeLuca et al., 2019; Luk & Bialystok, 2013; Xia et al., 2025; Xie & Chen, 2025). Most studies, however, have examined these dimensions individually or combined them into aggregate scores. Person-centered approaches extend this framework by grouping individuals with similar multidimensional language experience profiles, thereby revealing recurring configurations that may be obscured by binary classifications or isolated continuous measures. Indeed, the configurations identified to date have differed across populations: profiles among Turkish-Dutch children were organized around L1 and L2 use and speech proficiency (Francot et al., 2021), whereas those identified in young adults were defined primarily by relative age of acquisition and overall proficiency (Chung-Fat-Yim et al., 2025). In contrast, bilingual phenotypes in our cohort of older Chinese American adults were differentiated predominantly by L2 experience and spoken-written balance, with limited differences in L1 experience. These differences suggest that bilingual profiles may represent population-specific configurations rather than universal types, potentially shaped by language pair, sociolinguistic environment, migration and educational histories, and life stage. In this cohort, the profiles captured distinct combinations of spoken and written L2 experience: Cluster 1 combined moderate spoken proficiency with limited written experience; Cluster 2 showed high proficiency across modalities alongside greater use and dominance; and Cluster 3 showed intermediate proficiency with greater written experience than Cluster 1. Moderate modularity and bootstrap agreement support within-sample stability while underscoring that these profiles represent distinguishable configurations along a continuous spectrum of bilingual experience, rather than sharply bounded, longitudinally stable, or biologically fixed categories. While no group differences in cognitive scores survived FDR correction (Table S1), ages of acquisition of both currently dominant languages differed across phenotypes. Notably, the Literacy-Imbalanced group reported earlier acquisition of its currently second-most dominant language than the Balanced Biliterate group (median 4 versus 12 years), despite lower current written proficiency. This contrast highlights the distinction between acquisition timing and current literacy, suggesting that schooling and subsequent opportunities for reading and writing warrant consideration alongside age of acquisition.

Written L2 experience emerged as a prominent dimension of heterogeneity within this cohort, underscoring that spoken bilingualism need not entail comparable literacy across languages. Although L1 written proficiency was consistently high across phenotypes, written L2 proficiency, use, and dominance varied substantially. These written dimensions were associated with intrinsic language-network connectivity, whereas corresponding spoken associations were not significant. Prior research links literacy to differences in connectivity among visual and language-related networks and suggests that reading across writing systems engages both shared and script-specific neural processes (López-Barroso et al., 2020; Perfetti et al., 2007). Studies of Chinese–English bilinguals further suggest that neural recruitment during L2 reading reflects both native-language reading experience and the visual demands of the second writing system, consistent with assimilation into and accommodation by existing reading circuitry (Nelson et al., 2009). These processes may be particularly relevant to Chinese–English bilinguals, given the contrasting demands that logographic Chinese and alphabetic English place on visual-orthographic processing and orthography-to-phonology mapping (Sun et al., 2015; Tan et al., 2003; Wen et al., 2018). Our findings extend this predominantly task-based literature by linking written L2 experience to intrinsic cortical and cortico-cerebellar connectivity in later adulthood.

A notable feature of the imaging results was that phenotype-related differences did not reside in classical left perisylvian language cortices. Instead, group differences emerged primarily in right posterior cerebellar regions, with peaks in lobule VI and Crus I, with written-L2 measures additionally implicating frontal, parietal, and occipital regions. This pattern highlights variation in cortico-cerebellar connectivity across language-experience profiles. Prior research links these pathways to language processing, monitoring, sequencing, and control (Casto et al., 2026; Liu et al., 2025; Malik-Moraleda et al., 2022; Tang et al., 2025; Yuan et al., 2022). More broadly, our findings are consistent with models of bilingual language control in which language recruits distributed brain networks that adapt to language context and proficiency (Green & Abutalebi, 2013; Liu et al., 2021).

The involvement of the right posterior cerebellum is particularly noteworthy. Although traditionally regarded primarily as a motor coordination structure, the cerebellum is now increasingly being recognized as an integral component of distributed systems supporting higher-order cognitive and linguistic functions (Schmahmann et al., 2019; Turker et al., 2023), including phonetic processing, language prediction, and syntactic comprehension (Esver et al., 2025; Lesage et al., 2017; Zhang et al., 2024). Emerging bilingualism studies further suggest that cerebellar regions, including Crus I/II and lobule VI, participate in bilingual language control and experience-dependent network organization (Liu et al., 2025; Pliatsikas et al., 2014; Tang et al., 2025). Early L2 acquisition has also been associated with greater efficiency along an interhemispheric cortico-cerebellar pathway (Gracia-Tabuenca et al., 2024). Of particular relevance to the biliteracy findings, right lobule VI and adjacent posterior cerebellar territories have been implicated in reading across Chinese and English writing systems (Li et al., 2022). The present study identified differences in cerebellar connectivity with the intrinsic language network across data-driven bilingualism-biliteracy phenotypes in older adults.

The direction of these associations raises the possibility that written L2 experience relates to how cerebellar systems interact with the language network. Literacy-Imbalanced Bilinguals showed greater cerebellar connectivity than both Balanced Biliterate and Written-Leaning Bilinguals, while complementary analyses linked higher written L2 proficiency and dominance to lower cerebellar connectivity. One possible interpretation is that more limited written L2 experience is accompanied by closer integration of cerebellar systems supporting monitoring, prediction, and control, whereas greater literacy experience may be associated with more specialized or automatized language processing. However, weaker resting-state coupling does not itself demonstrate greater processing efficiency or reduced cognitive effort. Task-based and longitudinal studies are needed to evaluate this account.

The later-life focus of this study extends a literature that has largely characterized bilingual neuroplasticity in children and younger adults, during periods of active language learning and heightened neural plasticity (Gracia-Tabuenca et al., 2024; Kousaie & Klein, 2025; Reverberi et al., 2018; Wang et al., 2025). Our findings indicate that associations between multidimensional language experience and intrinsic network organization are present in later adulthood, even among individuals with decades of bilingual language use. These findings complement epidemiological evidence linking multilingualism to more favourable aging-related outcomes (Amoruso et al., 2025) by characterizing language-network organization in later adulthood, rather than directly addressing the debated contribution of bilingualism to cognitive reserve (Calvo et al., 2016). Clinically, our study also underscores the importance of characterizing older bilingual and multilingual individuals beyond a binary bilingual designation: assessing spoken and written experience separately may reveal meaningful heterogeneity that would otherwise be overlooked if literacy were assumed to follow from spoken proficiency. Relating these separately measured dimensions to network connectivity also permits a more precise description of language-related neural variation. Key strengths of this study include its focus on an underrepresented population in bilingualism research, modality-specific characterization of language proficiency and usage, data-driven derivation of population-grounded bilingual-biliteracy profiles, and complementary evidence from categorical phenotype comparisons and continuous analyses.

Several limitations should be considered when interpreting these findings. First, the cross-sectional design precludes causal inference and captures language-experience profiles at a single point in later adulthood; these profiles should therefore not be interpreted as fixed characteristics or developmental trajectories. Longitudinal studies could further elucidate the evolution of these profiles and their neural correlates. Second, language measures were based primarily on self-report and should be complemented in future studies by objective assessments of proficiency and usage. Third, resting-state connectivity reflects intrinsic covariance rather than task-evoked processing and therefore cannot identify the cognitive operations engaged during active language use or distinguish among the proposed mechanisms of efficiency, compensation, and specialization. Moreover, significant associations for written but not spoken L2 measures do not establish a difference between modalities. Finally, the profiles and their neural correlates were identified in cognitively healthy older Chinese American adults and may not generalize to populations with different linguistic, educational, migration, or clinical backgrounds.

In summary, this study identified population-grounded bilingualism–biliteracy phenotypes distinguished primarily by L2 experience and spoken–written balance, with corresponding differences in cerebellar connectivity with the language network. Complementary analyses linked written L2 experience to cortical and cortico-cerebellar connectivity. Together, these findings highlight the value of incorporating literacy into multidimensional accounts of bilingualism and of assessing spoken and written experience separately to characterize language-related neural variation in later adulthood.

## Acknowledgements

This study was conducted within the Chinese American cohort of the LINGHUA study, a research program examining multilingual experience in relation to cognitive and brain aging across Chinese American, Indian, and Mexican American cohorts. We would like to thank the participants and their families for their generous contributions to this work. We are also grateful to Jana Klein, Xinge Zhao, Alyssa Chen, Florence Wang, Kunhua Cheng, and Yun-Ting Wang at UCSF, for their invaluable assistance with data collection and entry.

## Data availability

The data supporting the findings of this study are not publicly available due to institutional ethical and privacy policies. De-identified data may be made available from the corresponding authors upon reasonable request, subject to institutional approval and applicable data-sharing agreements.

## Author Contributions

B.L.T. led the conceptualization of the study, with contributions from S.A. F.L., M.L.M., and B.L.T. developed the methodology. F.L. and Y.C. performed the formal analyses and prepared the visualizations. F.L., Y.C., B.L.T., J.W., K.L., and X.Z. contributed to data collection. F.L., X.Z., J.W., and K.L. curated the data. S.O., G.M.B., M.P., S.A., and B.L.T. provided resources and acquired funding. F.L. prepared the initial manuscript draft, and B.L.T. revised the Introduction and Discussion, refining the conceptual framing and interpretation. M.L.M. and B.L.T. provided supervision. J.W., K.L., and B.L.T. coordinated project administration. All authors critically reviewed, edited, and approved the final manuscript.

