## Supplementary Materials for "Not All Bilinguals Are Alike: Cerebellar Language Network Connectivity Varies Across Data-Driven Bilingual Phenotypes"


**Competing interests:** The authors declare none.


**Corresponding author:**

Boon Lead Tee, MD, MS

Edward and Pearl Fein Memory and Aging Center, University of California, San Francisco

675 Nelson Rising Lane, Suite 190, San Francisco, CA 94158, USA

Email: boonlead.tee@ucsf.edu

### Supplementary Material

#### Table S1. Cognitive performance across bilingualism – biliteracy phenotypes

| Cognitive measure | Cluster 1 | Cluster 2 | Cluster 3 | p-value | FDR q-value |
| --- | --- | --- | --- | --- | --- |
| CASI total score | 98.00 [95.60, 99.38] | 97.85 [95.00, 99.00] | 97.70 [96.10, 98.30] | 0.723 | 0.901 |
| MMSE total score | 30.00 [28.00, 30.00] | 29.00 [28.50, 30.00] | 29.00 [29.00, 30.00] | 0.708 | 0.901 |
| CASI long-term memory | 10.00 [10.00, 10.00] | 10.00 [10.00, 10.00] | 10.00 [10.00, 10.00] | 0.685 | 0.901 |
| CASI short-term memory | 12.00 [11.20, 12.00] | 11.45 [9.93, 12.00] | 11.40 [10.60, 12.00] | 0.397 | 0.794 |
| CASI attention | 8.00 [8.00, 8.00] | 8.00 [7.00, 8.00] | 8.00 [8.00, 8.00] | 0.183 | 0.663 |
| CASI mental manipulation | 10.00 [10.00, 10.00] | 10.00 [10.00, 10.00] | 10.00 [10.00, 10.00] | 0.961 | 0.961 |
| CASI orientation | 18.00 [18.00, 18.00] | 18.00 [18.00, 18.00] | 18.00 [18.00, 18.00] | 0.794 | 0.908 |
| CASI abstraction and judgment | 12.00 [11.00, 12.00] | 11.00 [11.00, 12.00] | 12.00 [11.00, 12.00] | 0.166 | 0.663 |
| CASI language | 10.00 [10.00, 10.00] | 10.00 [10.00, 10.00] | 10.00 [10.00, 10.00] | 0.296 | 0.687 |
| CASI visual construction | 10.00 [9.50, 10.00] | 10.00 [9.25, 10.00] | 10.00 [8.50, 10.00] | 0.496 | 0.900 |
| CASI animal fluency | 10.00 [10.00, 10.00] | 10.00 [9.25, 10.00] | 10.00 [10.00, 10.00] | 0.728 | 0.901 |
| Confrontation Naming Test, 15-item version | 14.00 [14.00, 15.00] | 13.00 [12.25, 15.00] | 14.00 [12.00, 15.00] | 0.255 | 0.663 |
| Semantic fluency: animals | 15.50 [12.25, 19.00] | 15.00 [10.00, 17.00] | 16.50 [13.25, 18.00] | 0.234 | 0.663 |
| Semantic fluency: vegetables | 15.00 [12.50, 16.50] | 15.00 [12.00, 17.00] | 15.00 [13.50, 16.75] | 0.803 | 0.908 |
| Common Objects Memory Test: delayed recall | 8.00 [8.00, 9.00] | 8.50 [8.00, 9.00] | 8.00 [7.00, 8.00] | 0.547 | 0.900 |
| Reading total score | 6.00 [6.00, 6.00] | 6.00 [6.00, 6.00] | 6.00 [6.00, 6.00] | 0.317 | 0.687 |
| California Verbal Learning Test: delayed recall | 9.00 [7.75, 9.00] | 8.00 [6.00, 8.00] | 9.00 [7.25, 9.00] | **0.013** | 0.338 |
| Digit span forward: longest span | 8.00 [7.00, 9.00] | 8.00 [7.00, 9.00] | 8.00 [7.00, 8.00] | 0.728 | 0.901 |
| Digit span backward: longest span | 5.00 [5.00, 6.00] | 6.00 [5.00, 7.50] | 6.00 [5.00, 7.00] | 0.209 | 0.663 |
| Benson figure: copy | 16.00 [16.00, 16.00] | 16.00 [16.00, 16.00] | 16.00 [16.00, 16.00] | 0.951 | 0.961 |
| Benson figure: delayed recall | 13.00 [11.00, 15.00] | 12.00 [10.00, 15.00] | 13.00 [11.25, 14.00] | 0.554 | 0.900 |
| Stroop color naming: correct responses | 85.50 [71.50, 94.75] | 78.00 [70.00, 84.00] | 97.00 [69.75, 100.00] | 0.052 | 0.663 |
| Stroop interference: correct responses | 48.00 [42.25, 61.00] | 47.00 [40.00, 54.00] | 56.50 [46.00, 62.75] | 0.198 | 0.663 |
| Visual Object and Space Perception: correct responses | 9.00 [8.00, 10.00] | 9.00 [8.25, 10.00] | 8.50 [8.00, 10.00] | 0.898 | 0.961 |
| Trail Making Test, Part A: completion time (s) | 25.27 [20.00, 33.75] | 30.00 [24.00, 41.00] | 25.00 [22.60, 28.00] | 0.208 | 0.663 |
| Trail Making Test, Part B: completion time (s) | 63.00 [44.73, 86.75] | 66.00 [55.60, 82.50] | 50.00 [47.47, 67.43] | 0.214 | 0.663 |

Values are median [first quartile, third quartile]. Cluster 1: Literacy-Imbalanced Bilinguals; Cluster 2: Balanced Biliterate Bilinguals; Cluster 3: Written-Leaning Bilinguals. Group comparisons used Kruskal–Wallis tests or analysis of variance, as appropriate. FDR q-values reflect Benjamini–Hochberg correction for multiple comparisons; $q < 0.05$ indicates significance after correction. Bold p-values indicate uncorrected $p < 0.05$. No cognitive comparison survived FDR correction. CASI, Cognitive Abilities Screening Instrument; MMSE, Mini-Mental State Examination; FDR, false discovery rate. Completion times are in seconds; lower times indicate better performance.

**Table S2. Stability of community detection across network density thresholds**

| Density threshold | Number of clusters | Modularity | ARI vs. reference |
|---|---|---|---|
| 0.15 | 8 | 0.33 | 0.71 |
| 0.20 | 6 | 0.34 | 0.79 |
| **0.25** | **3** | **0.32** | **0.96*** |
| 0.30 | 3 | 0.30 | 0.92 |
| 0.35 | 3 | 0.28 | 0.77 |
| 0.40 | 3 | 0.21 | 0.80 |

*ARI, adjusted Rand index; reference, 25% density threshold. The ARI is slightly below 1.0 because of the stochastic nature of the Louvain algorithm.

Community structure was evaluated across density thresholds ranging from 15% to 40%. Thresholds below 25% produced fragmented solutions with a larger number of communities, whereas thresholds of 25% to 40% consistently recovered a three-community structure. The 25% threshold was retained as the minimum density yielding a stable, fully connected, and parsimonious partition.

**Table S3. Head motion and scan quality across bilingualism–biliteracy phenotypes**

| Motion / scan-quality measure | Cluster 1 | Cluster 2 | Cluster 3 | p-value |
| --- | --- | --- | --- | --- |
| | (N = 42) | (N = 57) | (N = 19) | |
| Mean framewise displacement (mm) | 0.166 (0.052) | 0.179 (0.049) | 0.172 (0.058) | 0.443 |
| Maximum framewise displacement (mm) | 0.951 (0.681) | 1.054 (1.121) | 0.763 (0.582) | 0.504 |
| Valid scan ratio | 0.902 (0.181) | 0.885 (0.175) | 0.912 (0.129) | 0.756 |

Values are mean (SD). Cluster 1: Literacy-Imbalanced Bilinguals (n = 42); Cluster 2: Balanced Biliterate Bilinguals (n = 57); Cluster 3: Written-Leaning Bilinguals (n = 19). Group comparisons used Kruskal–Wallis tests or analysis of variance, as appropriate; p-values are uncorrected. Framewise displacement is expressed in millimetres. Valid scan ratio is reported as a proportion; see the Image preprocessing section for scan-quality procedures. SD, standard deviation.

**Table S4.** Peak coordinates of the independent component identified as the language network

| Peak MNI coordinate | Cluster size (voxels) | Peak location | Additional anatomical coverage |
| --- | --- | --- | --- |
| −37, 31, 25 | 5,177 | Left middle frontal gyrus | Left inferior frontal gyrus, pars triangularis and pars opercularis |
| −41, −62, 43 | 2,440 | Left angular gyrus / inferior parietal lobule | Left supramarginal gyrus |
| −61, −40, −16 | 1,375 | Left posterior middle temporal gyrus | Left inferior and superior temporal gyri |
| 37, −71, −42 | 1,015 | Right cerebellar Crus I/II | |
| −6, 28, 43 | 496 | Left superior medial frontal cortex | Juxtapositional lobule cortex |
| −4, −35, 38 | 230 | Precuneus / posterior cingulate cortex | |
| 9, −82, −29 | 145 | Right posterior cerebellum | |
| 3, −56, −55 | 52 | Cerebellar vermis / lobule IX | |
| −32, 23, 2 | 49 | Left anterior insula | |

**Table S5. Differences in intrinsic language-network connectivity across bilingualism-biliteracy phenotypes**

| Contrast | Cluster-level P-FWE | Cluster size (voxels) | x | y | z | Peak location |
|---|---|---|---|---|---|---|
| ANCOVA | <0.001 | 292 | 10 | −80 | −14 | Right cerebellar lobule VI |
| | | | 20 | −74 | −18 | Right cerebellar lobule VI |
| | | | 28 | −74 | −20 | Right cerebellar lobule VI / Crus I |
| Literacy-Imbalanced> Balanced Biliterate Bilinguals | <0.001 | 429 | 12 | −78 | −16 | Right cerebellar lobule VI |
| | | | 14 | −86 | −24 | Right cerebellar Crus I |
| | | | 34 | −70 | −20 | Right cerebellar Crus I |
| Literacy-Imbalanced> Written-Leaning Bilinguals | 0.001 | 293 | 10 | −80 | −14 | Right cerebellar lobule VI |
| | | | 28 | −74 | −20 | Right cerebellar lobule VI / Crus I |
| | | | 20 | −68 | −16 | Right cerebellar lobule VI |

Analysis was adjusted for age, sex, and education.

**Table S6. Associations between written L2 experience and intrinsic language-network connectivity**

| Association | Cluster-level P-FWE | Cluster size | x | y | z | Peak location |
|---|---|---|---|---|---|---|
| L2 written proficiency | 0.007 | 198 | 12 | -78 | -16 | Right cerebellar lobule VI |
| | | | 0 | -86 | -24 | Cerebellar vermis, Crus I/II |
| | | | 14 | -86 | -24 | Right cerebellar Crus I |
| | 0.013 | 176 | -26 | 32 | 46 | Left middle frontal gyrus |
| | | | -16 | 30 | 50 | Left superior frontal gyrus |
| | | | -18 | 30 | 42 | Left superior frontal gyrus |
| L2 written dominance | 0.006 | 204 | 12 | -78 | -16 | Right cerebellar lobule VI |
| | | | 0 | -86 | -24 | Cerebellar vermis, Crus I/II |
| | | | 14 | -86 | -24 | Right cerebellar Crus I |
| | 0.013 | 175 | -26 | 32 | 46 | Left middle frontal gyrus |
| | | | -16 | 30 | 50 | Left superior frontal gyrus |
| | | | -24 | 26 | 38 | Left middle frontal gyrus |
| L2 written usage | 0.002 | 251 | -62 | -18 | 38 | Left postcentral gyrus |
| | | | -46 | -30 | 34 | Left supramarginal gyrus, anterior division |
| | | | -54 | -34 | 38 | Left supramarginal gyrus, anterior division |
| | 0.001 | 272 | 30 | -62 | 60 | Right superior parietal lobule |
| | | | 30 | -72 | 52 | Right lateral occipital cortex, superior division |
| | | | 34 | -54 | 56 | Right superior parietal lobule |
| | 0.021 | 157 | 20 | -80 | -18 | Right cerebellar Crus I |
| | | | 14 | -78 | -14 | Right occipital fusiform cortex |
| | | | 30 | -72 | -10 | Right occipital fusiform cortex |
| | 0.027 | 123 | -28 | -60 | 60 | Left superior parietal lobule |
| | | | -26 | -62 | 52 | Left precuneus cortex |

Analysis was adjusted for age, sex, and education.

**Figure S1. Complementary evaluation of the three-phenotype solution using hierarchical clustering.**

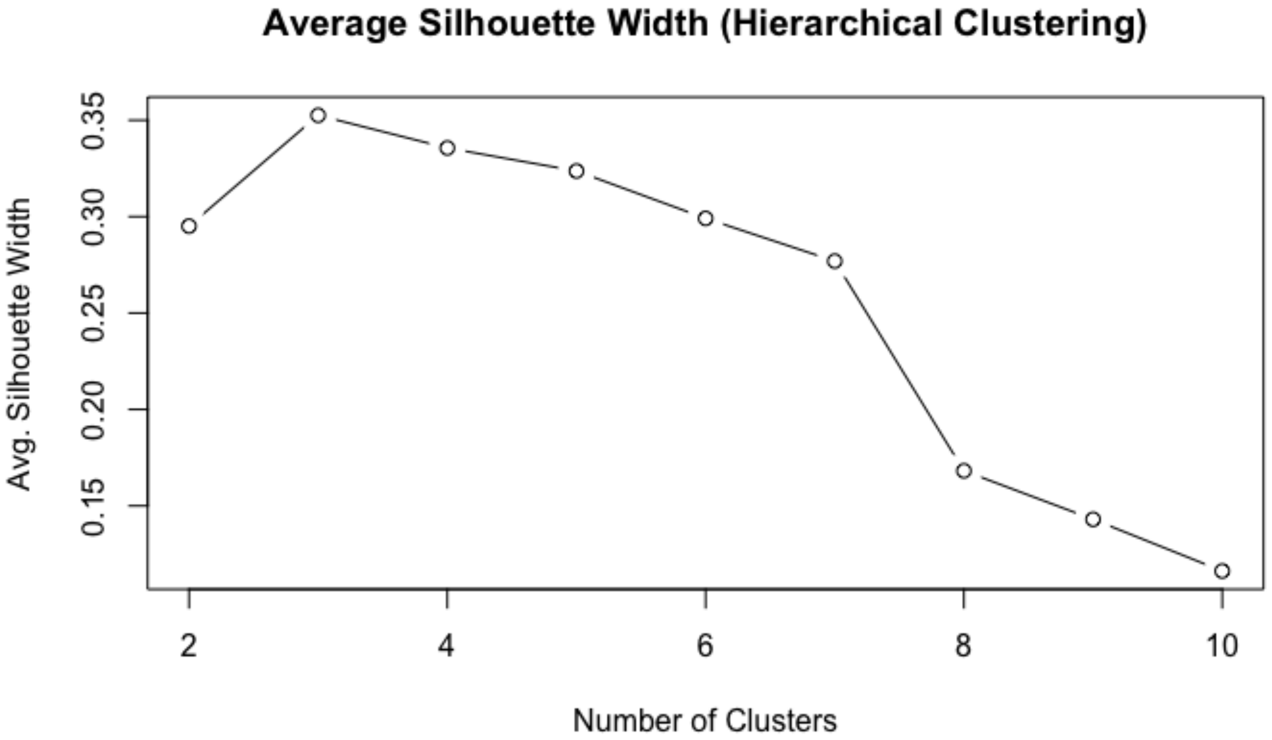


**Figure S1. Complementary evaluation of the three-phenotype solution using hierarchical clustering.**
Hierarchical clustering was applied to the same multidimensional language-experience features used in the community-detection analysis. Evaluation of solutions ranging from two to ten clusters using average silhouette width supported a three-cluster solution, providing complementary evidence for the number of groups identified by graph-based community detection in the same data.

### Figure S2. Resting-state language-network component identified by independent component analysis.

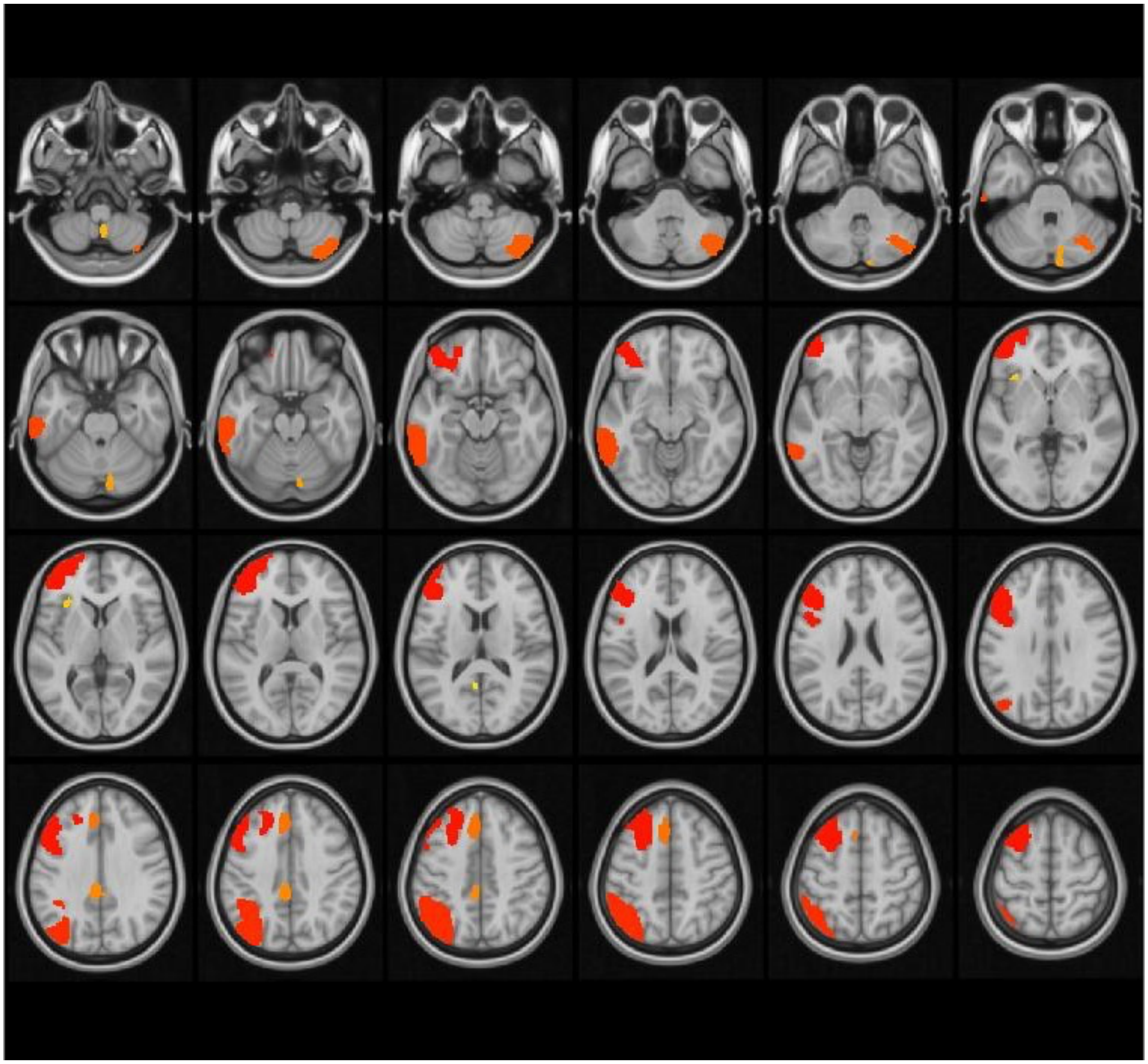

**Figure S2. Resting-state language-network component identified by independent component analysis.**
Group independent component analysis identified 40 intrinsic connectivity components. The language-related component was selected based on overlap with the CONN language-network template (Dice coefficient = 0.27), left-hemispheric lateralization, and prominent loadings in canonical language regions, including the inferior frontal gyrus, angular gyrus, and superior temporal gyrus.
